# Bacterial ribosomes hibernate in complex with elongation and recycling factors

**DOI:** 10.64898/2026.12.23.776504

**Authors:** Karla Helena-Bueno, Lewis I. Chan, Sergey V. Melnikov

## Abstract

In this manuscript, we characterize elusive components of the ribosome hibernation machinery that have been overlooked throughout decades of research on ribosome hibernation in bacteria. Previous studies have demonstrated that the ability of bacterial cells to survive persistent stress and starvation relies on the process of ribosome hibernation, in which cells convert their most metabolically expensive molecular components, the ribosomes, from an active into a storage state. For nearly forty years, our understanding of the mechanism of bacterial ribosome hibernation has been dominated by a model in which ribosomes, no longer bound to mRNAs and tRNAs, associate with small protective proteins known as ribosome hibernation factors — primarily HPF in bacteria— and remain in storage until conditions improve. Here, we show that this understanding — based on studies of ribosomes isolated by harsh biochemical protocols — is incomplete as it describes a fragment of a wider range of actual complexes of hibernating ribosomes. Using gentler isolation protocols, we obtain high-resolution cryo-EM structures showing that ribosomes of the best-studied model bacterium, *Escherichia coli*, hibernate in complex not only with HPF/RaiA proteins but also with translational GTPases, including EF-G, and the recycling factor RRF. We then show that this feature is shared by other bacteria, including the human pathogens *Pasteurella multocida* and *Moraxella catarrhalis*, pointing to a broader conservation of this mechanism across bacteria. Overall, our work reveals that when ribosomes enter hibernation, their conserved functional site, the L7/L12 stalk, retains the ability to recruit translational GTPases, allowing these proteins to participate in the normal process of bacterial ribosome hibernation. We further show that the HPF/RaiA proteins cooperate with the L7/L12 stalk to retain translational GTPases on hibernating ribosomes by using an ancient patch of tRNA-mimicking residues that likely emerged 4 billion years ago and has been retained in most bacterial clades. These findings reveal the elusive components and the universal logic of ribosome hibernation, showing that — contrary to the prevalent model in which ribosomes are protected solely by small proteins of the HPF/RaiA family — hibernating ribosomes are in fact stored as delicate, multi-protein complexes that can likely sense energy and undergo rapid recycling during bacterial exit from dormancy. This work also illustrates that a much more accurate and complete understanding of ribosome hibernation and molecular dormancy can be discovered by using gentler protocols that allow for a high-resolution observation of native biological complexes of hibernating ribosomes with lesser damage to their delicate assembly.

## INTRODUCTION

Ribosome hibernation factors were initially characterized as proteins that bind ribosomes during starvation or stress^1,2^. Subsequent studies revealed that they play an important role in protecting cells from death during prolonged exposure to hostile environments^3–8^. For example, genetic knockouts in *Escherichia coli*, *Mycobacterium smegmatis*, *Staphylococcus aureus* and *Pseudomonas aeruginosa* showed that, in the absence of hibernation factors, starved and stressed cells experience accelerated degradation of ribosomal RNA, up to 100-fold^5,6,12,13^. As a result, these genetically deficient cells exhibit a severe depletion of functional ribosomes, leading to up to 400-fold higher mortality after just a few hours of stress or a few days of starvation^3,4,6,12^. Thus, ribosome hibernation factors have been established as proteins that help cells survive in hostile environments by safely storing inactive ribosomes until conditions improve.

Subsequent studies suggested that, in most bacteria, ribosome hibernation is governed by proteins of the HPF family, which include two structurally similar proteins, HPF and RaiA, in *E. coli*. Homologs of these proteins were found in ∼90% of representative bacteria^14–16^, and structural studies in model bacteria showed that HPF binds the decoding site and the mRNA channel of vacant ribosomes^18,19^, thereby shielding these sites from damage by nucleases^6,13^. Overall, these studies proposed a model in which most bacteria stored their ribosomes solely in complex with proteins of the HPF family, while in some species HPF binds inactive ribosomes in complex with an hibernation factor, such as RMF in some γ-proteobacteria^2^, RTOF in Actinobacteria^21^ and Balon in a small fraction bacterial species scattered across the tree of life^22^. This model of storage of vacant ribosomes bound to small hibernation factor molecules have dominated the field for over two decades and became the textbook definition of bacterial ribosome hibernation.

In this study, we show that this model is incomplete and in fact describes only a fragment of the naturally occurring complex of hibernating ribosomes. Specifically, we show that sucrose gradient fractionation, a method widely accepted in the field, destroys the delicate native structure of hibernating ribosomes, stripping them of two conserved components that bind vacant ribosomes alongside HPF: EF-G, a dual-function protein that acts in both translation elongation and ribosome recycling, and its recycling partner RRF.

These findings fundamentally revise our understanding of how bacteria store their most metabolically expensive molecular machines, the ribosomes, during prolonged stress and starvation. Furthermore, because EF-G and RRF are characterized as factors of ribosome recycling as well as energy sensing (EF-G), our work suggests that hibernating ribosomes can sense nutrient status to initiate recycling and reactivate protein synthesis when growth conditions improve.

Our findings also point to a better way of studying ribosome hibernation. By capturing elusive components of native hibernating complexes — and by determining their molecular structures and rotation states, — our work provides structural templates for locating these complexes directly in living cells and tissues by cryo-electron tomographs, a method whose success currently depends on accurate templates for functional states annotation. Furthermore, our work suggests that gentler purification similar to the one in this study can open the way to uncovering a much richer molecular machinery of dormancy by preserving the fragile complexes of hibernating ribosomes without sacrificing resolution.

## RESULTS AND DISCUSSION

### Gentler ribosome isolation reveals conserved and elusive components of bacterial ribosome hibernation

Our interest in the structural characterization of hibernating ribosomes from *E. coli* arose from previous studies suggesting that this species, and likely many other bacteria, carry a highly sophisticated machinery for ribosome hibernation, which involves many elusive and currently uncharacterized components^14,23^. For example, previous reports have shown that *E. coli* carry at least seven proteins involved in ribosome hibernation, but only three of them — HPF, RaiA and RMF — have been characterized structurally as the major components of the ribosome hibernation machinery^18,19^. Other proteins, including YqjD, ElaB, YgaM and Sra^24–26^, were characterized genetically, observed in biochemical and proteomics studies of hibernating ribosomes, but have never been observed in structures of ribosomes isolated from stressed or starved *E. coli*.

Here, we reasoned that these elusive factors may be lost during the relatively harsh but conventional protocols for ribosome isolation for structural studies. Most of these protocols rely on sucrose gradient fractionation^27–30^, which tends to strip ribosome-associated factors — because ribosome samples in a gradient are typically diluted ∼100-fold relative to cell lysates, thereby shifting the binding equilibrium toward dissociation, and because any factor that transiently dissociates from the ribosome sediments more slowly than the ribosome is physically separated from it, making this dissociation irreversible.

To test for this apparent loss and minimize it, we compared ribosomes isolated by sucrose gradients with ribosomes isolated by a faster protocol that requires no lysate dilution and takes only ∼10–15 minutes of sample handling after cell disruption. This protocol is based on mixing lysates with polyethylene glycol (PEG) — a precipitant routinely used to induce protein crystallization and to stabilize labile protein complexes for structural biology^31^. We grew *E. coli* cells to stationary phase (2 days), isolated their ribosomes using the two protocols, and used cryo-EM to compare the additional ligands bound to them (**Methods**).

Our analysis revealed that ribosomes isolated by sucrose gradients indeed contained a lower fraction of RaiA/HPF (these proteins share the same fold and binding site in the mRNA channel and are indistinguishable in our maps). Both protocols yielded ribosomes fully occupied by E-site tRNA, yet RaiA/HPF occupancy was only 30% in the sucrose gradient sample, compared with 75% in the PEG sample (**Fig. 1a**).

**Figure 1.**
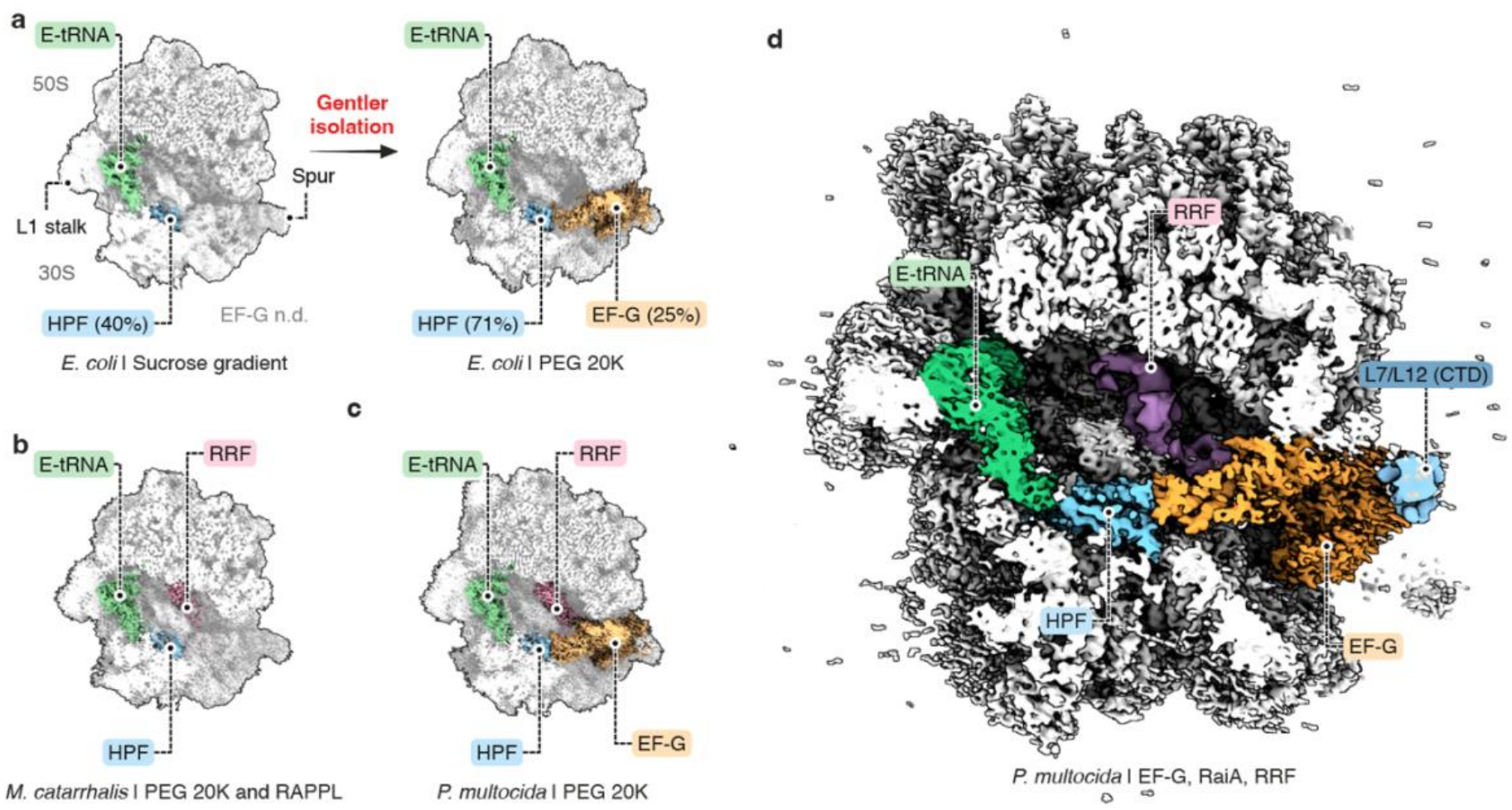
Gentle purification of bacterial ribosomes reveals elusive participants of ribosome hibernation, the translation factors EF-G and RRF. **(a)** Cryo-EM maps of ribosomes isolated from stationary-phase *E. coli*, showing how isolation conditions appear to affect which proteins we are able to detect as components of the ribosome hibernation machinery. Only particle classes lacking peptidyl-tRNA are compared. The left map is from ribosomes isolated by a conventional protocol based on sucrose-gradient centrifugation. These ribosomes carry only E-site tRNA and the hibernation factors HPF/RaiA, consistent with the current model of ribosome hibernation. The right map is from ribosomes isolated by a gentle protocol that avoids dilution and gradient separation and instead precipitates crude ribosomes with PEG 20,000. These ribosomes carry not only a higher occupancy of HPF but also detectable levels of EF-G and RRF. (b,c) Ribosomes isolated by the rapid protocols from the human pathogens *Moraxella catarrhalis* (**b**) and *Pasteurella multocida* (**c**), showing the presence of EF-G and of the recycling factor RRF in addition to the previously reported HPF. Overall, the panels show that bacterial ribosomes associate with recycling-related factors that are present in quantities comparable to those of hibernation factors and represent systematically overlooked components of bacterial ribosome hibernation. (d) Cryo-EM map illustrates the structure of one of the most prevalent states of hibernating ribosomes in *P. multocida*, which comprises ribosome-bound elongation factor EF-G, recycling factor RRF, deacylated tRNA in the E site, and protein RaiA. The association between EF-G and the hibernating complex involves its cooperative binding to both RaiA and the L7/L12 stalk.

**Figure 2.**
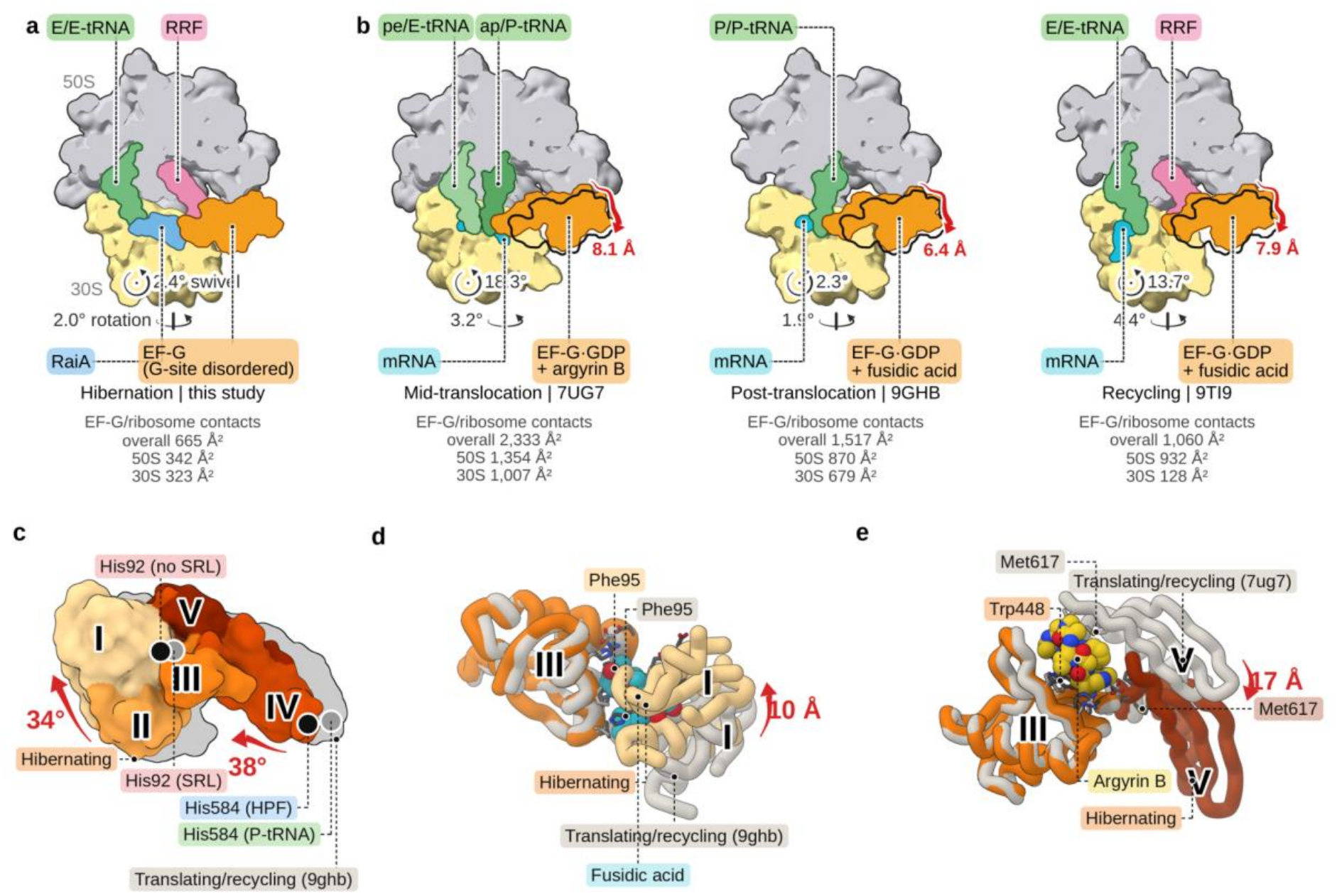
EF-G adopts a hibernation-specific domain arrangement that dismantles its drug-binding sites. (**a**) Cut-away view of the hibernating ribosome showing the location of RaiA, RRF, E-site tRNA and EF-G (this study, *P. multocida*). The view shows that hibernating ribosomes adopt a partially rotated state, nearly identical to the previously characterized post-translocation conformation of translating ribosomes. Head swivel and body rotation are measured relative to a non-rotated 70S ribosome (PDB 7k00). (**b**) The same view of three previously reported EF-G complexes observed during protein synthesis, with the black outline marking the position of EF-G in the hibernating complex. Red arrows show the displacement of EF-G domains I–II in the hibernating state relative to the translocating/ recycling states. (**c**) Surface of EF-G from the hibernating complex superposed on domain III with EF-G from the post-translocation complex (grey silhouette; PDB 9ghb). Red arrows show the rotation of domains I–II and IV–V from the post-translocation to the hibernating state. (**d**,**e**) Superposition of the fusidic acid (**d**) and argyrin B (**e**) binding sites in translating or recycling and hibernating EF-G, aligned on domain III. Each drug is shown in its position from the translating ribosome; residues within 4 Å of the drug are shown as sticks. Each drug binds at the interface of domain III with a partner domain (domain I for fusidic acid; domain V for argyrin B). In hibernating EF-G, these partner domains are displaced, so that domain I occupies the fusidic acid position and the argyrin B pocket is split into two halves, showing that both sites are dismantled. Residues are numbered as in *E. coli* EF-G. Overall, the figure illustrates that, compared with all previously studied complexes, EF-G forms far fewer contacts with the hibernating ribosome and adopts a conformation incompatible with EF-G-targeting antibiotics.

Furthermore, the “consensus” maps of *E. coli* ribosomes isolated by PEG precipitation showed density not only for RaiA/HPF and E-site tRNA, but also for several additional proteins, including the recycling factor RRF, the dual-function elongation/recycling factor EF-G, as well as lesser quantities of other translational GTPases. This finding suggested that both factors can act as native components of hibernating ribosomes in bacteria. To test this idea, we isolated ribosomes from two other starved bacteria, the pathogens *Moraxella catarrhalis* and *Pasteurella multocida*, both of which carry RaiA homologs^14^. In both species, we observed that ribosomes contained EF-G and/or RRF in addition to HPF, indicating that these translation factors are indeed genuine components of naturally occurring hibernating complexes — complexes that are disrupted by sucrose gradients, leaving us with a fragmented and incomplete view of how bacterial ribosomes are stored.

Because the occupancy of RaiA, EF-G and RRF was highest in the samples from *P. multocida*, we separated the ribosome images by focused classification to test whether the three proteins are present in ribosomal hibernating complexes simultaneously. We found that they indeed were either bound the ribosome concurrently, forming a complex in which EF-G contacted both HPF and RRF, or were present in what appeared to be partially disrupted complexes lacking one or two of these proteins (**Fig. 1a**, **fig. S1**).

Thus, using gentler protocols of ribosome purification, we found that our current and decades-old view of hibernating ribosomes as vacant ribosomes bound solely by proteins of the HPF/RaiA family is most likely an artefact of complex dissociation during purification, and that the actual hibernation apparatus of bacterial ribosomes in *E. coli* and likely many other bacterial species includes two elusive members among the well-characterized ribosome-binding proteins: EF-G and RRF.

### EF-G adopts a hibernation-specific domain arrangement that dismantles its drug-binding sites

We next examined how EF-G and RRF interact with hibernating ribosomes compared to their previously reported interactions with translating and terminating ribosomes^32–35^. Both proteins have been previously characterized as factors of protein synthesis, with EF-G playing a dual role as a GTP-dependent elongation factor and as a recycling factor, and RRF acting as a recycling factor that stimulates the dissociation of ribosomes into subunits after the termination of protein synthesis^36–38^.

Our analysis showed that, compared the post-termination complex of bacterial ribosomes (comprising RRF, EF-G and deacylated tRNA), the domain I of RRF occupied the same site on the 50S subunit, whereas its domain II was rotated to occupy the cavity between domains III and V of EF-G. EF-G, however, was bound in a manner distinct from its association with both post-termination as well as elongation complexes of the ribosome (including both mid- and post-translocation states). Specifically, the overall position of EF-G was shifted by ∼10 Å towards the ribosome surface, away from the deeper site it occupies between the subunits of translating and terminating ribosomes, and its association with the ribosome was markedly weaker: EF-G buried only ∼550 Å² with the two subunits, compared with 1,500–2,200 Å² in translating or post-termination ribosome complexes.

This observation could potentially explain the ready loss of EF-G during the isolation of hibernating ribosomes and shows that EF-G engages the ribosome in two structurally distinct modes, depending on whether the ribosome is translating or hibernating.

To understand how EF-G in this shallow position can still retain its association with the decoding center of the ribosome and HPF in the ribosomal P site, we compared the domain organization of EF-G between the two states. EF-G is built of five domains, and our analysis showed that the hibernation-associated EF-G has a domain organization markedly different from the closely similar conformations observed in translating and post-termination complexes. Specifically, superposition on domain III of the hibernating and post-translocating structures showed that domains I–II and domains IV–V swing towards each other around domain III, by 34° and 38° respectively. Domains I and II move together as a rigid body, whereas domains IV and V also rotate relative to one another, by about 16°.

This domain rearrangement dismantles what was previously described as structurally conserved drug-binding sites of EF-G. Previous studies showed that EF-G is the target of two families of antibiotics, with the first, argyrin B, binding a conserved pocket between domains III and V, and the second, fusidic acid, between domains III and I. We observed that in the hibernating complex these domains are displaced by 17 Å and 10 Å respectively, so that the two halves of the argyrin B pocket no longer meet and the site ceases to exist, while domain I occupies the fusidic acid-binding pocket. Thus, we found that EF-G in hibernating ribosomes adopts a conformation incompatible with EF-G-targeting antibiotics, likely rendering hibernating ribosomes resistant to these drugs.

### EF-G on hibernating ribosomes is misaligned with the GTPase-activating center

Our comparison of the EF-G structures in hibernating versus translating and recycling ribosomes revealed another hibernation-specific feature of EF-G: the lack of structural alignment between the catalytic residues of EF-G (e.g. His92) and the GTPase-activating center (the sarcin–ricin loop, SRL, of the ribosome). Specifically, we observed that, unlike the conserved position of the nucleotide-binding pocket of EF-G in the vicinity of the SRL in translating and recycling ribosomes, in the hibernating complex this pocket (with disordered switches and no signal for a bound nucleotide) was moved ∼8 Å away from the SRL (**Fig. 3**). This structural observation provided an insight into how EF-G can associate with ribosomes under growth conditions characterized by low levels of energy, including low levels of GTP: our structures illustrate that the association between EF-G and the translational GTPase-activating center does not involve the GTP-bound-like state contacts seen in the translating and recycling complexes, indicating that EF-G can associate with hibernating ribosomes in a GTP-independent manner.

**Figure 3.**
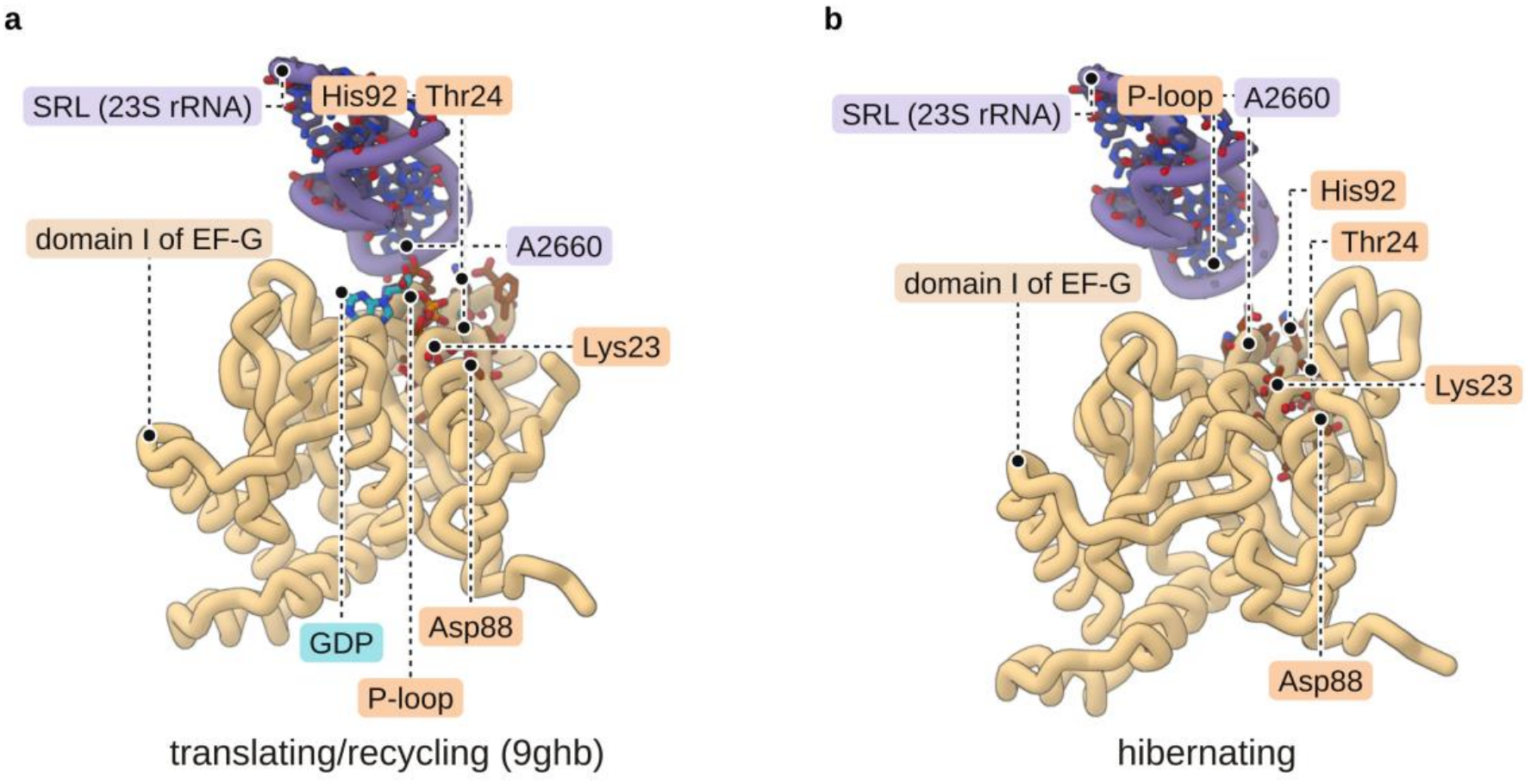
The ribosome-binding interface of hibernating ribosomes shields the GTPase-activating center but excludes GTPase activation. Structures comparing the association of EF-G with the GTP-ase activating center of the ribosome (SRL) in translating (a) and (b) hibernating complexes illustrate that EF-G contacts with hibernating ribosomes avoid the direct interaction between the GTP-binding site (particularly, the catalytic residue His92) and the GTPase-activating center.

### EF-G associates with HPF via conserved tRNA-mimicking residues of HPF

Our examination of the EF-G/HPF interface showed that EF-G binds HPF with the same two loops in domain IV that are used to recognize the P-site tRNA anticodon in translocating and post-termination complexes. These include the highly conserved loops including residues 508-512 and 584-587 (*E. coli* numbering) (**Fig. 4a**). Thus, our structures revealed that this interface of domain IV of EF-G has a dual specificity, for tRNAs during the elongation and recycling stages of protein synthesis and for hibernation factors of the HPF/RaiA family during ribosome hibernation.

**Figure 4.**
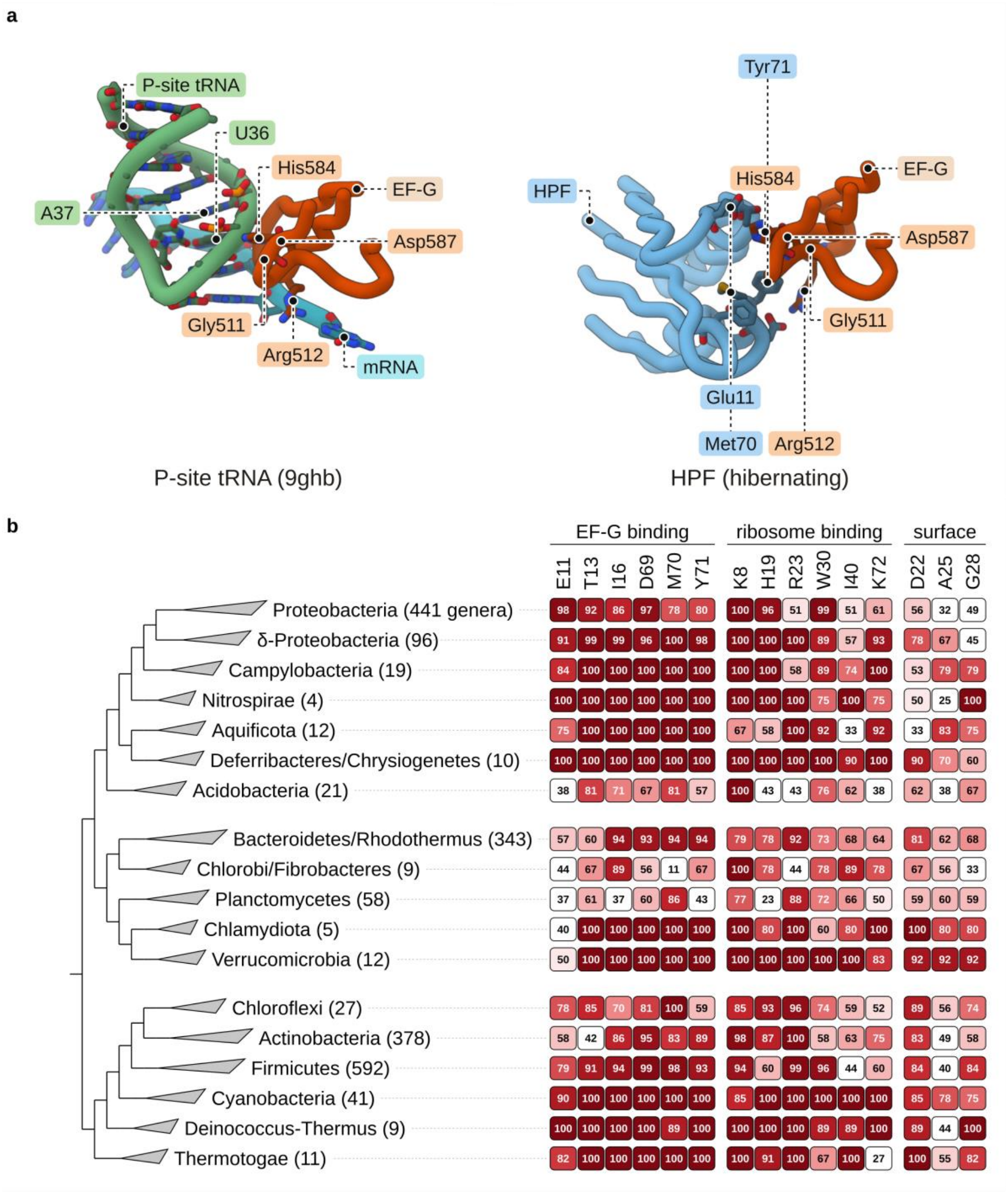
EF-G associates with HPF through tRNA mimicry, explaining four billion years of HPF evolution. (**b**) Conservation of the HPF surface in Gammaproteobacteria. Residues that contact EF-G are the most highly conserved residues on the HPF surface (mean similarity 96% in RaiA and 98% in HPF), exceeding not only poorly conserved surface residues that are not engaged in ribosome binding (68% and 54%) but also the residues that mediate contacts between HPF and the ribosome (80% and 94%), illustrating strong selective pressure to preserve the EF-G-binding surface. Similarity was calculated from 149 RaiA and 642 HPF sequences (one species per genus).

**Figure 5.**
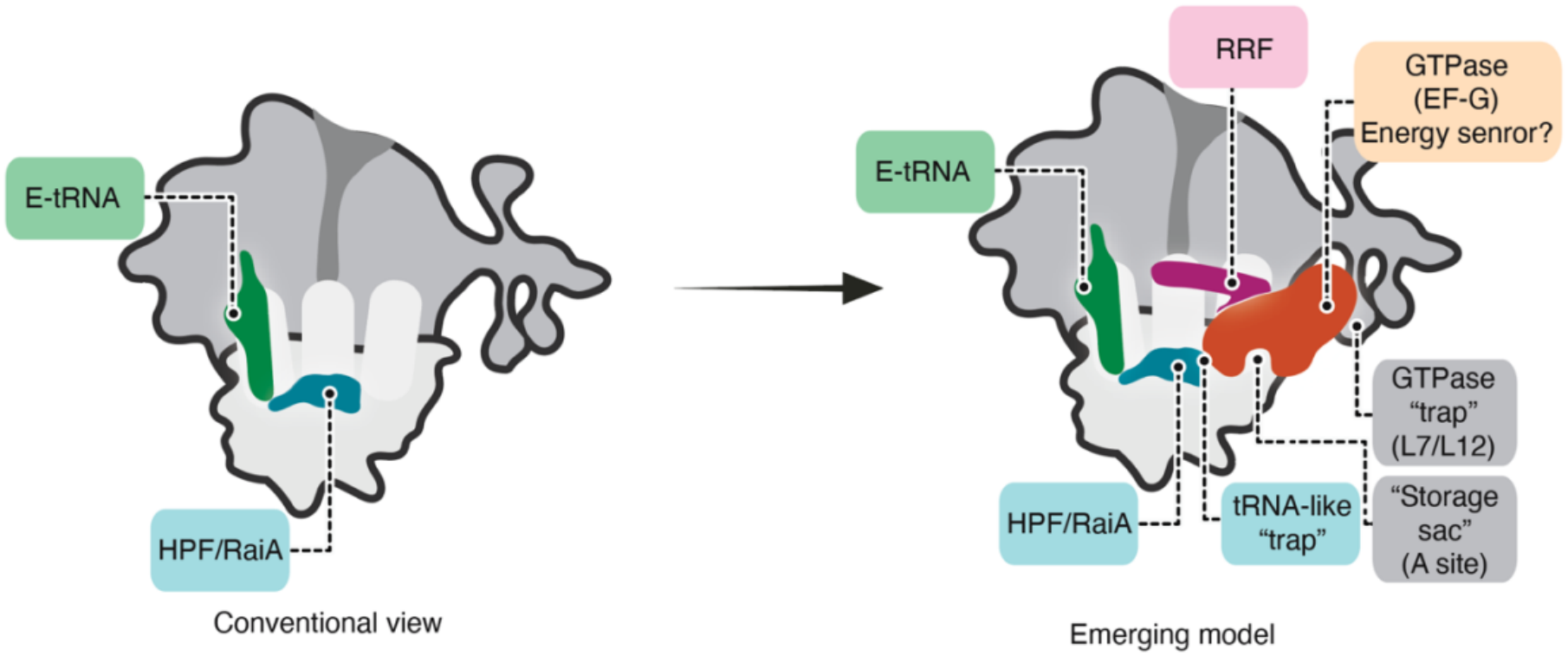
Bacterial ribosomes hibernate in complex with translation factors. The schematic summarizes the apparent model of ribosome hibernation emerging from this study. This study shows that when ribosomes transition to hibernation by associating with the hibernation factors HPF/RaiA, their functional site, the L7/L12 stalk, retains the ability to engage with translation factors, thereby recruiting translation factors to the A site of hibernating ribosomes. Hibernating ribosomes lack mRNA or P-site tRNA (which are invariably present in translating ribosomes), but the presence of HPF/RaiA allows hibernating ribosomes to stabilize the binding of translation factors (EF-G) in the A site due to the presence of the ancient and highly conserved tRNA-mimicking patch on the surface of the HPF/RaiA globule. This cooperative interactions of HPF/RaiA and the ribosomal L7/L12 stalk with translation factors appear to transform the vacant A site of hibernating ribosomes into a sort of molecular sac for storage of translation factors during ribosome hibernation. This model therefore reveals that hibernating ribosomes are stored in bacterial cells in complex not only with hibernation factors, but also with translation factors — proteins that can sense the energy status of the cell through their dependence on GTP and that serve as targets of antibiotics.

On the HPF side, the interaction is mediated by conserved patches of negatively charged and hydrophobic residues, including E11, D69, M70 and Y71, so that HPF/RaiA presents to EF-G a surface that mimics tRNA. Our evolutionary analyses showed that these HPF/RaiA residues are ancient and likely preexisted in the ancestor of all modern bacteria (**Fig. 4b**). This finding is remarkable because HPF sequences evolve rapidly, and only a handful of residues — those that bind the ribosome and those that hold the fold — remain conserved^14^. Specifically, we observe that in most phyla, the EF-G-binding residues show the highest conservation among the surface residues, exceeding the conservation even of those residues involved in ribosome recognition. This exceedingly high conservation indicates that EF-G association with HPF is under the strong selective pressure that has been acting on HPF since at least the origin of bacterial species (**Fig. 4b**).

### Implications to the potential ability of hibernating ribosomes to sense energy status and activate translational restart during exit from dormancy

In this study we demonstrate that milder biochemical protocols can reveal natural participants of ribosome hibernation that have been overlooked for decades, even in the most commonly studied bacterium, *E. coli*. Our data indicate that bacterial ribosomes are stored not simply in complex with HPF/RaiA proteins—considered as a text-book knowledge— but as larger assemblies in which the A site of ribosomes serves as a “molecular sack” in which to store translational GTPases during ribosome hibernation.

Importantly, our study shows that the ribosomal L7/L12 stalk acts as a participant of ribosome hibernation process. When ribosomes hibernate, this conserved feature of bacterial ribosomes retains its ability to associate with translational GTPases during ribosome hibernation, allowing these essential and energy-sensing proteins to participate in ribosome hibernation. This recruitment involves cooperation between the L7/L12 stalk and the conserved patch of tRNA-mimicking residues that engage the tRNA-binding residues of GTPases (EF-G). As a result, the ribosomal A site of hibernating ribosomes likely serves as a “molecular sac” for safe storage of translational GTPases, illustrating that bacteria likely store their ribosomes in complex with many proteins recruited to the L7/L12 stalk, possibly allowing not only the protection of the ribosome itself (including its GTPase-binding site) but also that of factors required for protein synthesis during prolonged periods of metabolic inactivity. This finding, therefore, provides molecular understanding and the logic of bacterial ribosome hibernation, which was thought to involve the association of ribosomes solely with hibernation factors in the overwhelming number of experimental systems.

This actual composition of hibernating bacterial complexes immediately suggests the reactivation mechanism. By identifying RRF and EF-G as normal and major components of the hibernation machinery, we show that ribosomes of *E. coli*, *P. multocida* and likely many other species are stored in complex with a well-characterized “GTP sensor”, whose activity depends on the energy status of the cell. This “built-in sensor” in the structure of hibernating ribosomes suggests that hibernating ribosomes sense the nutrient states of bacterial cells and detect improving conditions by responding to the levels of GTP and trigger their own recycling and the restart of protein synthesis when the growth conditions improve. This finding reveals a common principle of ribosome hibernation in bacteria and eukaryotes, in which ribosomes are stored not as complexes with a single hibernation factor molecule, but as assemblies of several interacting proteins that, in both cases, include the ribosomal translocase EF-G/eEF2^39–43^.

Finally, our work has implications for how hibernating ribosomes can be studied. By showing that milder protocols reveal additional components, we believe that this line of research will encourage the growing effort of our community to isolate hibernating ribosomes under more physiological conditions, so that their full composition can be resolved at high resolution with minimal disruption of these delicate assemblies. Because such structures are increasingly used as templates for cryo-ET searches, we also expect this line of work to help identify the complexes we describe here inside living cells, illuminating the highly sophisticated mechanism that allow living cells to preserve their most metabolically expensive components and thereby survive in hostile environments.

## METHODS

### Biomass production

Strains of *E. coli* (strain K12, NCTC 10538) and *M. catarrhalis* (NCTC 3625) were obtained from the National Collection of Type Cultures of Public Health of England. The strain of *P. multocida* (DSM 16031) was obtained from the DSMZ, German Collection of Microorganisms and Cell Cultures. To produce the stationary-phase biomass of *E. coli*, cells were cultured in Lysogeny Broth (10 g/L tryptone, 5 g/L yeast extract, 10 g/L NaCl) with shaking (SciQuip Incu-Shake Mini) at 200 r.p.m. at 37 °C until the cells reached stationary phase (OD_600_ ∼2.5) and were collected 48 hours after the OD had plateaued. To obtain the stationary-phase biomass of *P. multocida* and *M. catarrhalis*, freeze-dried cells were rehydrated in 10 mL of Brain Heart Infusion (BHI) broth (Merck 53286) and incubated on BHI agar for 24–72 hours at 37 °C to obtain colonies. Colonies were then cultured in BHI broth with shaking (SciQuip Incu-Shake Mini) at 150 r.p.m. at 37 °C until the cells reached stationary phase (OD_600_ ∼1.8–2.5), and were collected 24 hours after the OD had plateaued.

### Ribosome isolation

To obtain the ribosome samples from *E. coli*, *P. multocida* or *M. catarrhalis*, approximately 100 mL of stationary-phase culture per each species were centrifuged at 8,000 × g for 5 min at 4 °C, yielding ∼0.3-0.6 g of cell pellet. To lyse the cells, the pellets were resuspended in buffer A (50 mM Tris-HCl pH 7.5, 20 mM magnesium acetate and 50 mM KCl) at a 1:1 ratio of pellet to buffer (w/v). The resuspended cells were then transferred to 2-mL microcentrifuge tubes containing approximately 0.1 mL of 0.5 mm zirconium beads (Sigma-Aldrich BeadBug) and disrupted by shaking for 30-90 s at 6.5 m/s speed in a bead beater (Thermo FastPrep FP120 Cell Disrupter) at 4 °C to ensure continuous cooling. The samples were then centrifuged for up to 5 min at 4 °C and 16,000 × g to remove cell debris, and the resulting supernatants were collected and centrifuged for 1 min at 16,000 × g to remove the remaining debris.

To isolate ribosomes using the conventional method of sucrose fractionation, 0.25 mL of crude *E. coli* lysate was layered on top of 10–50% sucrose gradients in buffer A and centrifuged for 18 h at 16,000 × g at 4 °C in an SW41 Ti swinging-bucket rotor (Beckman Coulter). The gradients were then analyzed on a Gradient Station (BioComp Instruments), fractionated in 0.5 mL increments, and the samples corresponding to ribosome peaks (including 30S, 50S, 70S and 100S) were pooled, concentrated using 10 kDa MWCO Amicon Ultra 4 filters by centrifuging for 30 min at 8,000 × g to a concentration of ∼300 nM, aliquoted into 10 µL fractions and flash-frozen in liquid nitrogen for proteomic analysis.

To isolate ribosomes using a gentler protocol of ribosome isolation^31,44^, cell lysates were mixed with PEG 20k to a final concentration of ∼10% (w/v). The resulting samples were centrifuged for 5 min at 16,000g to obtain the precipitate containing crude ribosome samples. The obtained ribosome-containing pellets were then resuspended in buffer A to achieve a ribosome concentration of ∼100-300 nM as verified by sucrose gradients. For the *M. catarrhalis* samples, to reduce the viscosity of the crude ribosome samples obtained after PEG 20k precipitation, RAPPL protocol^45^ was used to further clean the ribosome samples. For this purpose, 100 µL of a poly-L-lysine magnetic beads suspension (Sigma, P4761) were washed twice with RAPPL wash buffer (100 mM HEPES-KOH pH 7.5, 50 mM KCl, 10 mM Mg(OAc)₂), and incubated with the *M. catarrhalis* ribosome sample for 15 min at 4 °C. Beads were then collected using a magnetic stand, washed three times with 100 µL of RAPPL wash buffer, and then mixed with 20 µL of the dissociation buffer (wash buffer containing 2 mg/L of poly-L-glutamic acid, Sigma) to dissociate ribosome complexes for 10 min at 4 °C. All obtained samples were divided into aliquots, flash-frozen in liquid nitrogen and used for cryo-EM.

### Cryo-EM grid preparation, data acquisition and data processing

To prepare cryo-EM grids, 2 µL of ribosome samples were loaded onto glow-discharged (20 mA, 90 s, PELCO easiGlow) Quantifoil grids (R1.2/1.3, 300 mesh, copper). Grids were blotted for 10-12 s (blotting force 7) at 100% humidity and vitrified using liquid nitrogen-cooled ethane in a Vitrobot Mark IV (Thermo Fisher Scientific). The grids with *P. multocida* and *E. coli* ribosomes were then used to collect data using a 300 kV Titan Krios electron cryo-microscope (Thermo Fisher Scientific) with a Falcon 4 detector located at the University of Leeds, UK. The *M. catarrhalis* dataset was collected at the electron Bio-Imaging Centre, Diamond Light Source, UK using a 300 kV Titan Krios electron cryo-microscope (Thermo Fisher Scientific) equipped with a FEI Falcon III detector. All datasets were processed using cryoSPARC v5.1.2^46^ as outlined in **figs S1-S3**.

### Sequence conservation analysis

Sequence conservation of HPF/RaiA proteins was analyzed essentially as described previously^14^: The structure of the *P. multocida* ribosome determined in this study was used as a reference for the following sequence conservation analysis. HPF and RaiA sequences from representative bacterial genomes were retrieved from the GTDB database (Release April 15, 2026) and assigned to protein families according to their domain organization. To avoid over-representation of densely sequenced lineages, sequences lacking full species names were discarded and a single representative species was retained per genus, yielding 3,065 sequences. Phyla were then grouped into the lineages shown in **Fig. 4b**. For each lineage, only the two-domain HPF family was analyzed where present, and the short HPF family otherwise, giving 2,088 sequences in total. Sequences of each lineage were aligned with MAFFT v7.505 using the L-INS-i algorithm (--localpair --maxiterate 1000) for alignments of up to 200 sequences and the FFT-NS-2 algorithm (--retree 2 --maxiterate 2) for larger sets. In each alignment, columns containing residues in at least 50% of sequences were retained, and their consensus sequence was aligned to *P. multocida* RaiA (BLOSUM62, gap-open −11, gap-extension −1) to locate the columns corresponding to the EF-G-binding, ribosome-binding and surface residues. Conservation at each position was expressed as the percentage of genera carrying a residue similar to the lineage consensus, with similarity defined as a BLOSUM62 score above zero, and with His additionally treated as similar to Lys and Arg.

## ACKNOWLEDGEMENTS

We would like to acknowledge the Astbury Centre for Structural Molecular Biology at the University of Leeds, the Newcastle University Structural Biology Facility (NUSBF) and the electron Bio-Imaging Centre at Diamond Light Source for their assistance in cryo-EM data collection and analysis, and members of the Centre for Bacterial Cell Biology for helpful comments during the preparation of this manuscript. This work was funded by the Biotechnology and Biological Sciences Research Council (BB/T008695/1 and APP39176 to S.V.M.) and the Royal Society, UK (ICA/R2/242249 to S.V.M.).

## AUTHOR CONTRIBUTION STATEMENT

K.H.-B., L.I.C. and S.V.M. designed the study. K.H.-B. and L.I.C. performed cell culture and established experimental conditions. K.H-B. L.I.C. and S.V.M. obtained ribosome samples, collected and analyzed the cryo-EM data. L.I.C and S.V.M. performed sequence conservation and covariation analyses. All authors contributed to the writing of the manuscript.

## REFERENCES

1. Garcia-Patrone, M. Mechanism of protein synthesis inhibition during stationary phase in Bacillus stearothermophilus. Mol. Cell. Biochem. 31, 97–103 (1980).

2. Wada, A., Yamazaki, Y., Fujita, N. & Ishihama, A. Structure and probable genetic location of a “ribosome modulation factor” associated with 100S ribosomes in stationary-phase Escherichia coli cells. Proc. Natl Acad. Sci. USA 87, 2657–2661 (1990).

3. Yamagishi, M. et al. Regulation of the Escherichia coli rmf gene encoding the ribosome modulation factor: growth phase- and growth rate-dependent control. EMBO J. 12, 625–630 (1993).

4. El-Sharoud, W. M. & Niven, G. W. The influence of ribosome modulation factor on the survival of stationary-phase Escherichia coli during acid stress. Microbiology 153, 247–253 (2007).

5. Akiyama, T. et al. Resuscitation of Pseudomonas aeruginosa from dormancy requires hibernation promoting factor (PA4463) for ribosome preservation. Proc. Natl. Acad. Sci. U. S. A. 114, 3204–3209 (2017).

6. Basu, A. & Yap, M.-N. F. Ribosome hibernation factor promotes staphylococcal survival and differentially represses translation. Nucleic Acids Res. 44, 4881–4893 (2016).

7. Kline, B. C., McKay, S. L., Tang, W. W. & Portnoy, D. A. The Listeria monocytogenes hibernation-promoting factor is required for the formation of 100S ribosomes, optimal fitness, and pathogenesis. J. Bacteriol. 197, 581–591 (2015).

8. Van Dyke, N., Chanchorn, E. & Van Dyke, M. W. The Saccharomyces cerevisiae protein Stm1p facilitates ribosome preservation during quiescence. Biochem. Biophys. Res. Commun. 430, 745–750 (2013).

9. Yoshida, H. et al. The ribosome modulation factor (RMF) binding site on the 100S ribosome of Escherichia coli. J. Biochem. 132, 983–989 (2002).

10. Maki, Y., Yoshida, H. & Wada, A. Two proteins, YfiA and YhbH, associated with resting ribosomes in stationary phase Escherichia coli. Genes Cells 5, 965–974 (2000).

11. Helena-Bueno, K., Chan, L. I. & Melnikov, S. V. Rippling life on a dormant planet: hibernation of ribosomes, RNA polymerases, and other essential enzymes. Front. Microbiol. 15, 1386179 (2024).

12. Trauner, A., Lougheed, K. E. A., Bennett, M. H., Hingley-Wilson, S. M. & Williams, H. D. The dormancy regulator DosR controls ribosome stability in hypoxic mycobacteria. J. Biol. Chem. 287, 24053–24063 (2012).

13. Prossliner, T., Gerdes, K., Sorensen, M. A. & Winther, K. S. Hibernation factors directly block ribonucleases from entering the ribosome in response to starvation. Nucleic Acids Res. 49, 2226–2239 (2021).

14. Chan, L. I. et al. Hibernation factors are prone to structural divergence and spontaneous loss in bacterial species. Nat. Commun. (2026) doi:10.1038/s41467-026-79971-y.

15. Madru, C., Bourgeois, G., Dulermo, R. et al. A family of ribosome hibernation factors widespread in Archaea. Nat. Commun. (2026) doi:10.1038/s41467-026-72341-8.

16. Souza, D. P., May, M. B., Carrion, J., Alva, V., Bisson, A. & Davis, J. H. A conserved archaeal protein with evolutionary links to bacterial ribosome hibernation and eukaryotic energy sensing. EMBO J. 45, 7564–7581 (2026).

17. Wells, J. N. et al. Structure and function of yeast Lso2 and human CCDC124 bound to hibernating ribosomes. PLoS Biol. 18, e3000780 (2020).

18. Vila-Sanjurjo, A., Schuwirth, B.-S., Hau, C. W. & Cate, J. H. D. Structural basis for the control of translation initiation during stress. Nat. Struct. Mol. Biol. 11, 1054–1059 (2004).

19. Polikanov, Y. S., Blaha, G. M. & Steitz, T. A. How hibernation factors RMF, HPF, and YfiA turn off protein synthesis. Science 336, 915–918 (2012).

20. Lo Conte, L., Chothia, C. & Janin, J. The atomic structure of protein-protein recognition sites. J. Mol. Biol. 285, 2177–2198 (1999).

21. Majumdar, S., et al. A novel Actinobacteria-specific ribosome hibernation factor in Mycobacterium tuberculosis. bioRxiv (2024) doi:10.1101/2024.11.25.625233.

22. Helena-Bueno, K. et al. A new family of bacterial ribosome hibernation factors. Nature 626, 1125–1132 (2024).

23. 23. Fishbein, S. Friends of the Ribosome: Translational Regulation in Mycobacteria. Doctoral dissertation, Harvard University, Graduate School of Arts & Sciences (2019).

24. Izutsu, K. et al. Escherichia coli ribosome-associated protein SRA, whose copy number increases during stationary phase. J. Bacteriol. 183, 2765–2773 (2001).

25. Yoshida, H., Maki, Y., Furuike, S., Sakai, A., Ueta, M. & Wada, A. YqjD is an inner membrane protein associated with stationary-phase ribosomes in Escherichia coli. J. Bacteriol. 194, 4178–4183 (2012).

26. Njenga, R. K. et al. Ribosome-inactivation by a class of widely distributed C-tail anchored membrane proteins. Structure 32, 2259–2275.e6 (2024).

27. Britten, R. J. & Roberts, R. B. High-resolution density gradient sedimentation analysis. Science 131, 32–33 (1960).

28. Spyrides, G. J. & Lipmann, F. Polypeptide synthesis with sucrose gradient fractions of E. coli ribosomes. Proc. Natl. Acad. Sci. U. S. A. 48, 1977–1983 (1962).

29. Noll, H. Characterization of macromolecules by constant velocity sedimentation. Nature 215, 360–363 (1967).

30. Rivera, M. C., Maguire, B. & Lake, J. A. Purification of 70S ribosomes. Cold Spring Harb. Protoc. 2015, pdb.prot081356 (2015).

31. Melnikov, S. Structure of the eukaryotic ribosome: tips and tricks. in Advancing Methods for Biomolecular Crystallography (eds. Read, R., Urzhumtsev, A. G. & Lunin, V. Y.) (Springer, Dordrecht, 2013).

32. Zhou, J., Lancaster, L., Donohue, J. P. & Noller, H. F. Crystal structures of EF-G-ribosome complexes trapped in intermediate states of translocation. Science 340, 1236086 (2013).

33. Tourigny, D. S., Fernandez, I. S., Kelley, A. C. & Ramakrishnan, V. Elongation factor G bound to the ribosome in an intermediate state of translocation. Science 340, 1235490 (2013).

34. Zhou, D., Tanzawa, T., Lin, J. & Gagnon, M. G. Structural basis for ribosome recycling by RRF and tRNA. Nat. Struct. Mol. Biol. 27, 25–32 (2020).

35. Gao, N. et al. Mechanism for the disassembly of the posttermination complex inferred from cryo-EM studies. Mol. Cell 18, 663–674 (2005).

36. Savelsbergh, A., Rodnina, M. V. & Wintermeyer, W. Distinct functions of elongation factor G in ribosome recycling and translocation. RNA 15, 772–780 (2009).

37. Hirashima, A. & Kaji, A. Purification and properties of ribosome-releasing factor. Biochemistry 11, 4037–4044 (1972).

38. Zavialov, A. V., Hauryliuk, V. V. & Ehrenberg, M. Splitting of the posttermination ribosome into subunits by the concerted action of RRF and EF-G. Mol. Cell 18, 675–686 (2005).

39. Anger, A. M. et al. Structures of the human and Drosophila 80S ribosome. Nature 497, 80–85 (2013).

40. Gluc, M. et al. SNOR promotes translation restart after dormancy. Nature 655, 516–524 (2026).

41. Seraj, Z. et al. In extracto cryo-EM reveals eEF2 as a major hibernation factor on 60S and 80S particles. eLife 15, RP110114 (2026).

42. Leesch, F. et al. A molecular network of conserved factors keeps ribosomes dormant in the egg. Nature 613, 712–720 (2023).

43. Brown, A., Baird, M. R., Yip, M. C. J., Murray, J. & Shao, S. Structures of translationally inactive mammalian ribosomes. Elife 7, e40486 (2018).

44. Ben-Shem, A., Garreau de Loubresse, N., Melnikov, S., Jenner, L., Yusupova, G. & Yusupov, M. The structure of the eukaryotic ribosome at 3.0 Å resolution. Science 334, 1524–1529 (2011).

45. Erath, J., Kemper, D., Mugo, E., Jacoby, A., Valenzuela, E., Jungers, C. F., Beatty, W. L., Hashem, Y., Jovanovic, M., Djuranovic, S. & Pavlovic Djuranovic, S. A rapid, simple, and economical method for the isolation of ribosomes and translational machinery for structural and functional studies. Nature Communications 16, 7185 (2025).

46. Punjani, A., Rubinstein, J. L., Fleet, D. J. & Brubaker, M. A. cryoSPARC: algorithms for rapid unsupervised cryo-EM structure determination. Nat. Methods 14, 290–296 (2017).

