## Supplementary material for "Bacterial ribosomes hibernate in complex with elongation and recycling factors": SI File

sergey.melnikov@ncl.ac.uk

#### Supplementary Figures

**Figure S1 |** Cryo-EM data processing outline for *E. coli* ribosomes isolated using PEG

**Figure S2 |** Cryo-EM data processing outline for *M. catarrhalis* ribosomes

**Figure S3 |** Cryo-EM data processing outline for *P. multocida* ribosomes

**Figure S4 |** Validation of the cryo-EM maps of hibernating ribosomes from *E. coli*

**Figure S5 |** Validation of the cryo-EM maps of hibernating ribosomes from *M. catarrhalis*

**Figure S6 |** Validation of the cryo-EM maps of hibernating ribosomes from *P. multocida*

**Figure S7 |** Examples of cryo-EM density for the ligands of interest

#### Supplementary Tables

**Table S1 |** Cryo-EM data collection, refinement and validation statistics

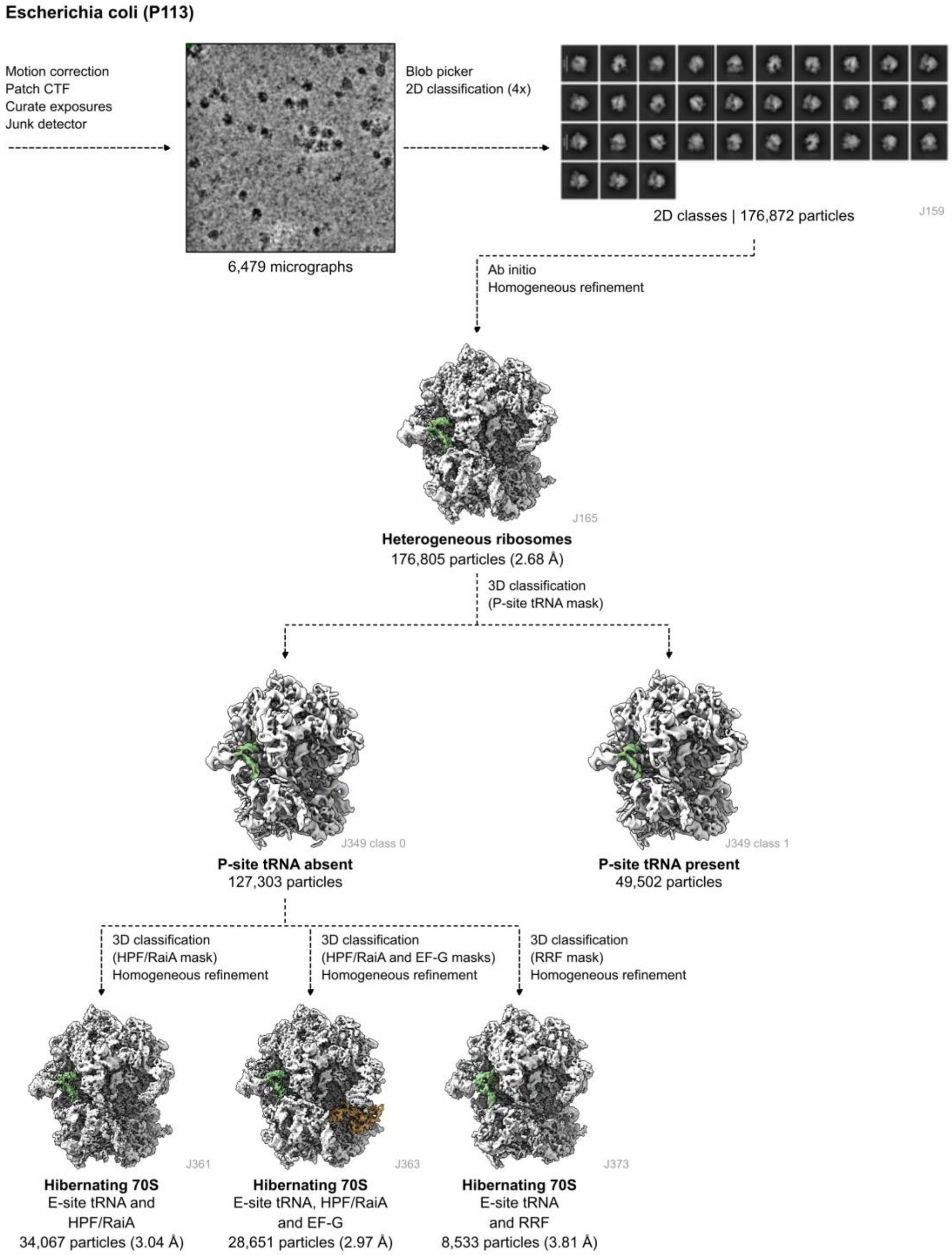

Figure S1 | Cryo-EM data processing outline for *E. coli* ribosomes isolated using PEG20k precipitation.

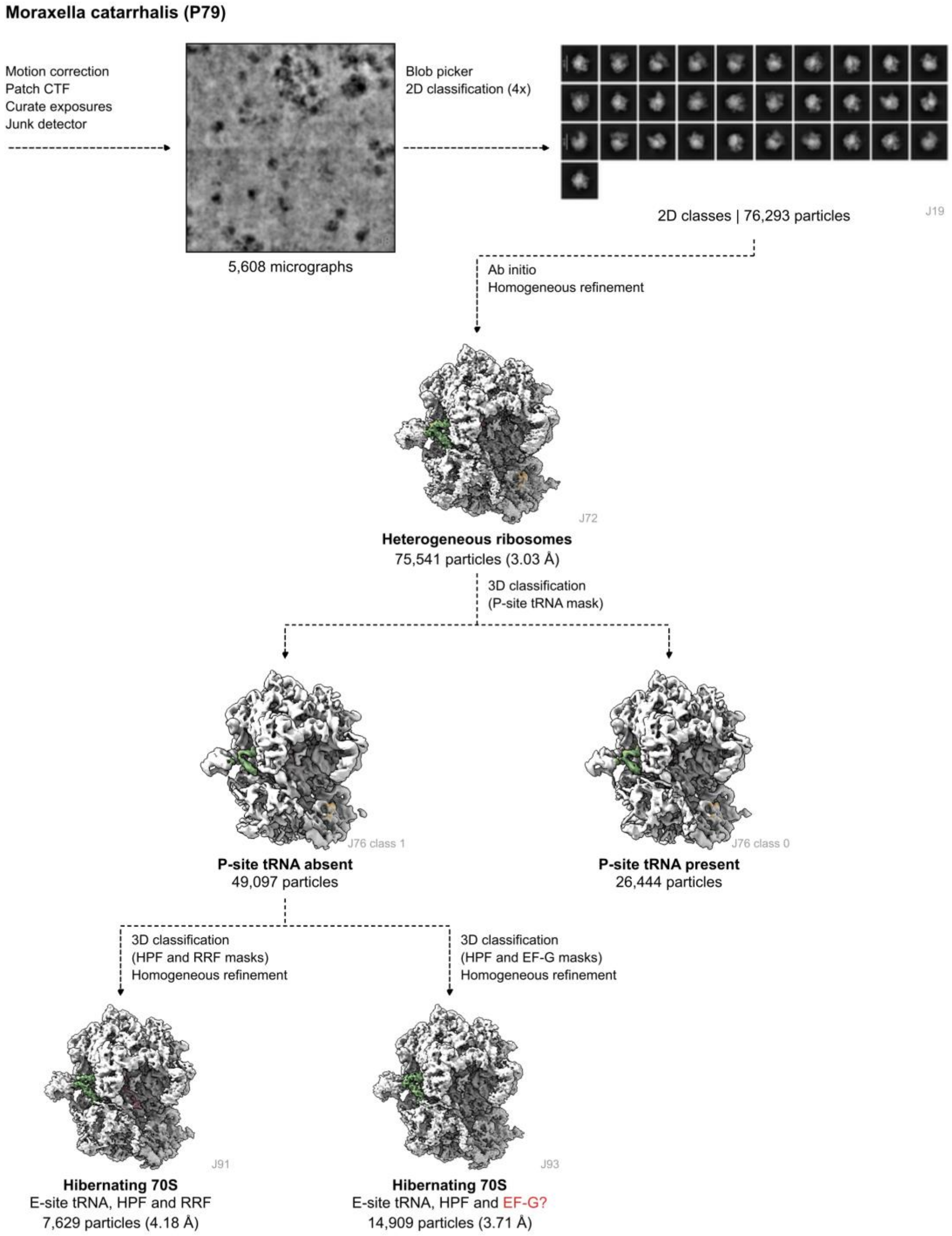

Figure S2 | Cryo-EM data processing outline for *M. catarrhalis* ribosomes.

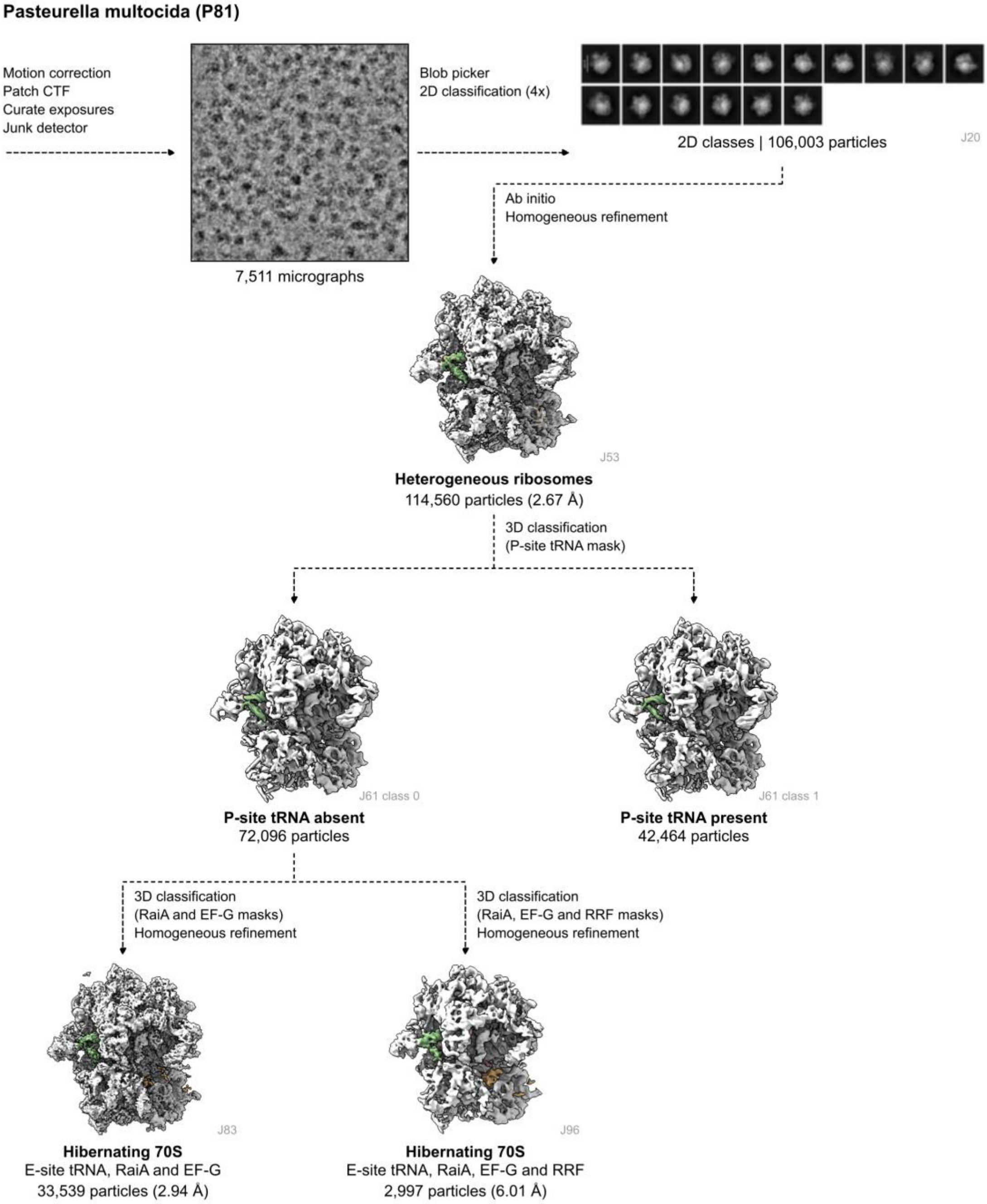

Figure S3 | Cryo-EM data processing outline for *P. multocida* ribosomes.

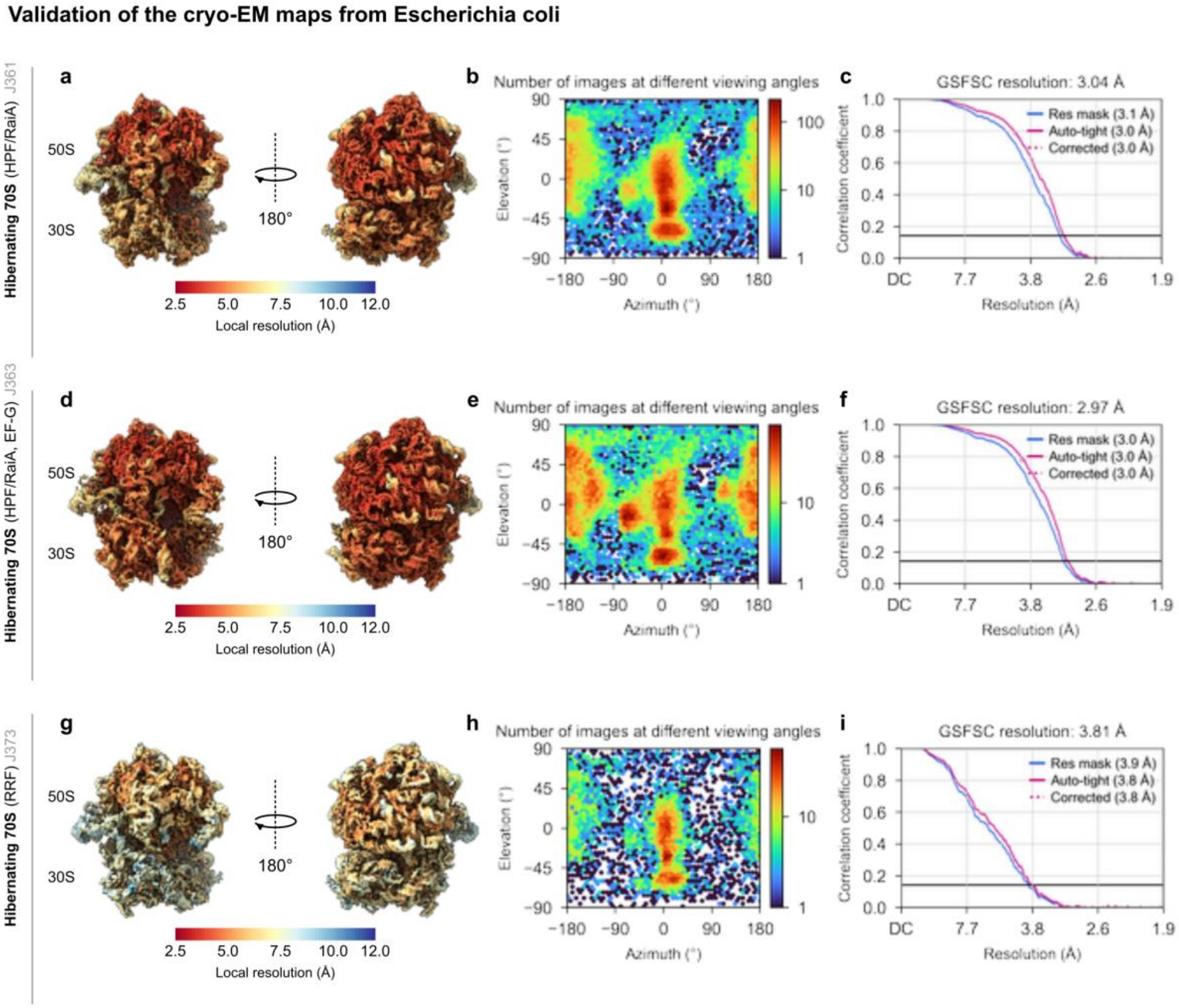

**Figure S4 | Validation of the cryo-EM maps of hibernating 70S ribosomes from *E. coli*.** a–c, E-site tRNA and HPF/RaiA (J361); d–f, E-site tRNA, HPF/RaiA and EF-G (J363); g–i, E-site tRNA and RRF (J373). a, d, g, Cryo-EM maps colored by local resolution, shown in two views (common color scale, 2.5–12.0 Å). b, e, h, Distribution of particle viewing directions. c, f, i, Gold-standard Fourier shell correlation (FSC) curves; the resolutions (3.04 Å, 2.97 Å and 3.81 Å) are estimated at FSC = 0.143.

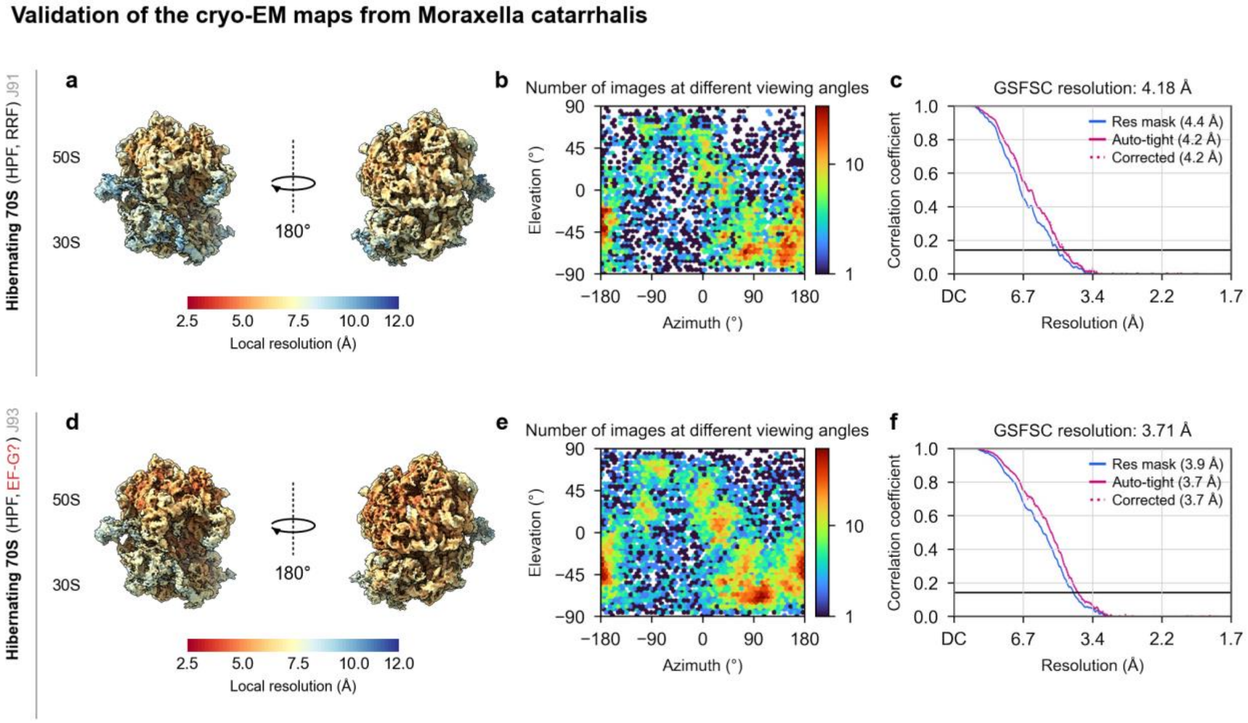

**Figure S5 | Validation of the cryo-EM maps of hibernating 70S ribosomes from *M. catarrhalis*.** a–c, E-site tRNA, HPF and RRF (J91); d–f, E-site tRNA, HPF and RRF (J93). a, d, Cryo-EM maps colored by local resolution, shown in two views (common color scale, 2.5–12.0 Å). b, e, Distribution of particle viewing directions. c, f, Gold-standard Fourier shell correlation (FSC) curves; the resolutions (4.18 Å and 3.71 Å) are estimated at FSC = 0.143.

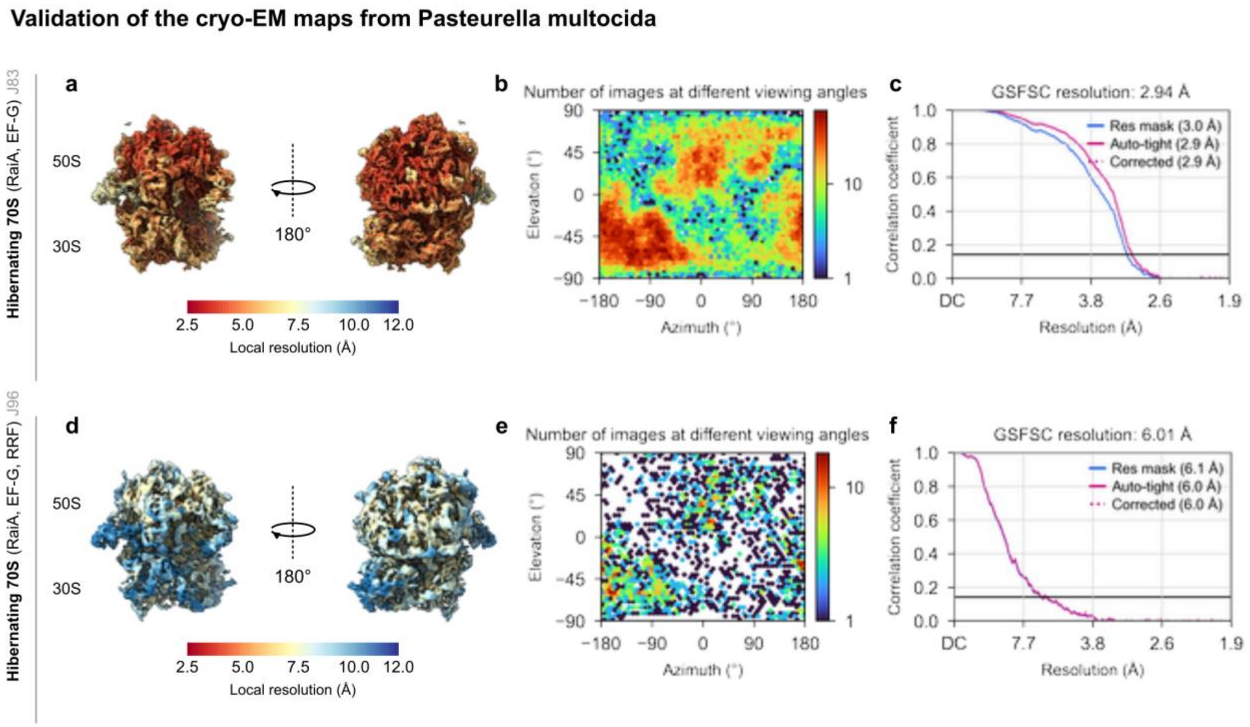

**Figure S6 | Validation of the cryo-EM maps of hibernating 70S ribosomes from *P. multocida*.** a–c, E-site tRNA, RaiA and EF-G (J83); d–f, E-site tRNA, RaiA, EF-G and RRF (J96). a, d, Cryo-EM maps colored by local resolution, shown in two views (common color scale, 2.5–12.0 Å). b, e, Distribution of particle viewing directions. c, f, Gold-standard Fourier shell correlation (FSC) curves; the resolutions (2.94 Å and 6.01 Å) are estimated at FSC = 0.143.

### E. coli 70S: ligands of interest

Each panel: modelled chain with cryo-EM density within 2.5 Å (grey); contour = half the median density at rRNA C4′ atoms.

#### J361 70S bound to E-site tRNA and HPF/RaiA (3.04 Å; contour 0.195)

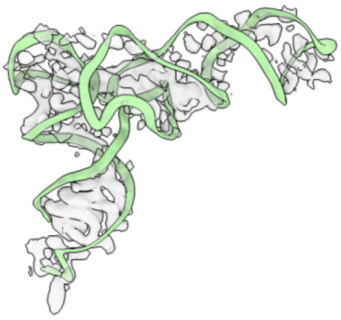

**E-site tRNA (chain w)**
residues 1–76, 76 modelled

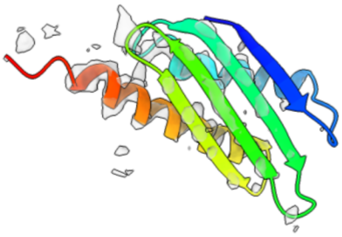

**HPF/RaiA (chain x)**
residues 1–95, 95 modelled

#### J363 70S bound to E-site tRNA, HPF/RaiA and EF-G (2.97 Å; contour 0.223)

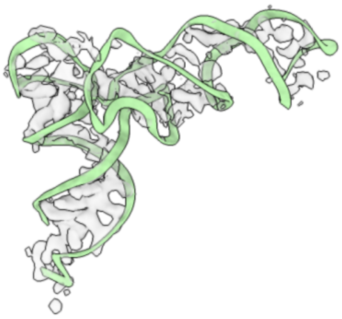

**E-site tRNA (chain w)**
residues 1–76, 76 modelled

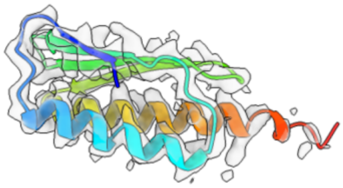

**HPF/RaiA (chain Ra)**
residues 3–98, 96 modelled

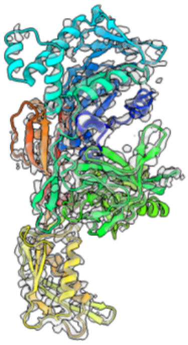

**EF-G (chain EG)**
residues 2–700, 636 modelled

#### J373 70S bound to E-site tRNA and RRF (3.81 Å; contour 0.124)

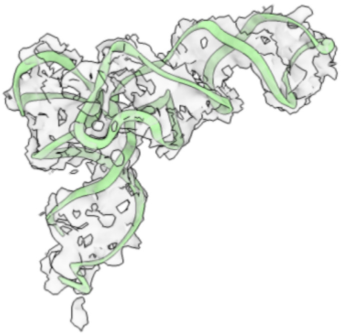

**E-site tRNA (chain w)**
residues 1–76, 77 modelled

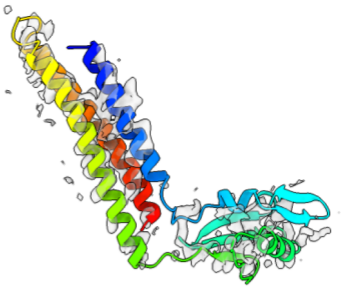

**RRF (chain RF)**
residues 2–183, 182 modelled

### M. catarrhalis 70S: ligands of interest

Each panel: modelled chain with cryo-EM density within 2.5 Å (grey); contour = half the median density at rRNA C4′ atoms.

#### J91 70S bound to E-site tRNA, HPF and RRF (4.18 Å; contour 0.067)

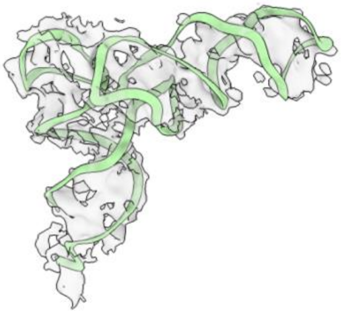

**E-site tRNA (chain w)**
residues 1–76, 76 modelled

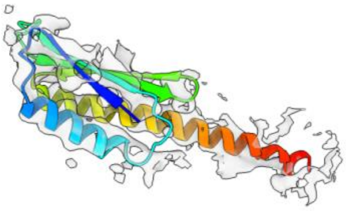

**HPF (chain Ra)**
residues 1–113, 113 modelled

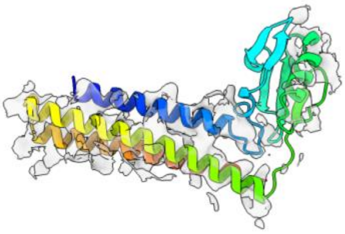

**RRF (chain AY)**
residues 1–184, 184 modelled

#### J93 70S bound to E-site tRNA and HPF (3.71 Å; contour 0.079)

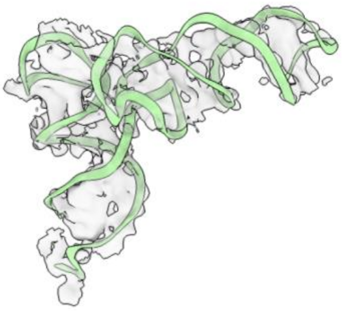

**E-site tRNA (chain w)**
residues 1–76, 76 modelled

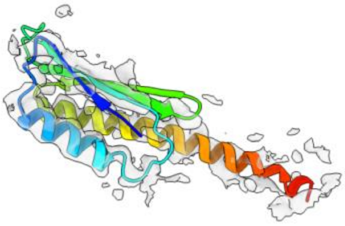

**HPF (chain Ra)**
residues 1–115, 114 modelled

HPF chain is a placeholder (M. caviae AlphaFold model). Weak density for EF-G is seen in J93 but no EF-G model was built.

#### Table S1 | Cryo-EM data collection, refinement and validation statistics.

| | *E. coli*<br>70S bound to HPF/RaiA and E-tRNA<br>**J361** | *E. coli*<br>70S bound to HPF/RaiA, EF-G and E-tRNA<br>**J363** | *E. coli*<br>70S bound to RRF and E-tRNA<br>**J373** | *M. catarrhalis*<br>70S bound to HPF, RRF and E-tRNA<br>**J91** | *M. catarrhalis*<br>70S bound to HPF, RRF and E-tRNA<br>**J93** | *P. multocida*<br>70S bound to RaiA, EF-G and E-tRNA<br>**J83** | 70S [illegible] |
|---|---|---|---|---|---|---|---|
| **[illegible] processing** | | | | | | | |
| | Titan Krios | Titan Krios | Titan Krios | Krios II | Krios II | Titan Krios | |
| | 300 | 300 | 300 | 300 | 300 | 300 | |
| | Falcon 4 | Falcon 4 | Falcon 4 | Falcon 4 | Falcon 4 | Falcon 4 | |
| | 130,000 | 130,000 | 130,000 | 105,000 | 105,000 | 130,000 | |
| [illegible]$^2$) | 45 | 45 | 45 | 50 | 50 | 45 | |
| | −0.3 to −1.6 | −0.3 to −1.6 | −0.3 to −1.6 | −0.3 to −1.6 | −0.3 to −1.6 | −0.3 to −1.6 | |
| | 0.95 | 0.95 | 0.95 | 0.831 | 0.831 | 0.95 | |
| | 6,479 | 6,479 | 6,479 | 5,608 | 5,608 | 7,511 | |
| | C1 | C1 | C1 | C1 | C1 | C1 | |
| [illegible]o.) | 34,067 | 28,651 | 8,533 | 7,629 | 14,909 | 33,539 | |
| [illegible] = 0.143 | 3.04 | 2.97 | 3.81 | 4.18 | 3.71 | 2.94 | |
| | E. coli v10 model (this lab); 4YBB; AF-P0A7L0 | E. coli v10 model (this lab); 9PYC; 4YBB; AF-P0A7L0 | - | AlphaFold on E. coli v10; 4YBB; 6H4N; 4V9D | AlphaFold on E. coli v10; 4YBB; 6H4N | AlphaFold on E. coli v10; 9PYC; 4YBB; 6H4N | |
| | 3.22 | 3.11 | 4.33 | 5.01 | 4.27 | 3.14 | |
| | 0.5 | 0.5 | 0.5 | 0.5 | 0.5 | 0.5 | |
| | 144,020 | 149,429 | 147,201 | 145,307 | 143,303 | 150,120 | |
| | 5,722 | 6,424 | 6,146 | 6,130 | 5,864 | 6,584 | |
| | 4,628 | 4,628 | 4,628 | 4,539 | 4,542 | 4,595 | |
| | 0 | 0 | 0 | 0 | 0 | 0 | |
| **[illegible] mean** | | | | | | | |
| | 9.8/316.2/77.3 | 15.8/333.6/77.4 | 21.9/269.6/108.8 | 28.3/1,036.7/155.6 | 17.3/1,022.9/122.0 | 6.3/794.7/68.4 | |
| | 1.1/421.7/97.2 | 0.0/345.2/82.4 | 0.0/468.4/132.6 | 89.9/978.5/171.9 | 0.0/668.8/141.1 | 0.0/323.9/76.3 | |
| | – | – | – | – | – | – | |
| | 0.003 | 0.002 | 0.002 | 0.002 | 0.003 | 0.003 | |
| | 0.550 | 0.476 | 0.426 | 0.422 | 0.463 | 0.525 | |
| | 2.13 | 2.05 | 1.78 | 1.63 | 1.64 | 1.45 | |
| | 6.11 | 5.97 | 6.67 | 10.94 | 9.88 | 5.34 | |
| | 2.95 | 2.64 | 0.80 | 0.00 | 0.56 | 1.02 | |
| | 93.17 | 94.02 | 93.81 | 97.64 | 97.34 | 97.14 | |
| | 6.72 | 5.87 | 5.94 | 2.33 | 2.64 | 2.86 | |
| | 0.11 | 0.11 | 0.25 | 0.03 | 0.02 | 0.00 | |

Statistics are from phenix.real_space_refine and phenix.validation_cryoem (Phenix 2.2) against the full map; MolProbity score computed from clashscore, rotamer outliers and Ramachandran favoured. Model resolution is the masked model–map FSC at 0.5. The models contain no ligands, ions or water. B-factor values are as found in the model files. Statistics are from the final models of 16 Dec 2026 (Refinement_statistics.xlsx; E. coli and M. catarrhalis validated on the PC, P. multocida on the MacBook, same Phenix version and settings). The P. multocida models were rebuilt to the type-strain (DSM 16031) sequence: J83 (v4) was then real-space refined, J96 (v3) was only locally edited, because whole-model refinement at 6.0 Å raised its clashscore from 8.6 to 17.6. J85 is not listed because J96 replaces it.

#### Data S1 | Cryo-EM maps and atomic models.
